# Germ Granule Atlas: An Interactive Database for Exploring Germ Granule Composition

**DOI:** 10.64898/2026.12.02.770871

**Authors:** Yu-Kuang Chu, Mira Bhandari, Wei-Sheng Wu, Heng-Chi Lee

## Abstract

Germ granules are biomolecular condensates found in germ cells across diverse organisms. Disruption of germ granule assembly can lead to developmental and gene regulatory defects, highlighting their important roles in germ cell development, viability, and fertility. Germ granules are not homogeneous structures but comprise distinct sub-compartments. In *C. elegans*, these compartments exhibit overlapping molecular compositions but also unique factors associated with specialized functions. Recent proteomic and proximity-labeling studies have generated extensive datasets identifying proteins associated with specific compartment within germ granule. However, these data remain scattered across publications, limiting their accessibility and integrative analysis. Here, we present the Germ Granule Atlas, an interactive database that integrates published germ granule proteomic datasets. The database enables users to explore the protein composition of individual compartments, search for proteins of interest, and compare their occurrence across experiments. We provide enrichment and confidence scores to represent quantitative enrichment measurements and detection consistency across independent datasets. Indeed, top ranking factors identified in the Z granule include WAGO-4, PID-2, and KIN-19, factors confirmed for their Z granule localization through imaging analysis. In addition, cross-compartment comparison readily identifies SIMR- and Mutator foci-specific factors. Together, the Germ Granule Atlas transforms previously dispersed proteomic datasets into an integrated resource for exploring germ granule composition, comparing molecular organization, and generating hypotheses about the molecular functions and evolution of germ granules. The Germ Granule Atlas is freely available at https://cosbi11.ee.ncku.edu.tw/Granule/.

## Introduction

Germ granules are membraneless biomolecular condensates that are widely observed in the germ cells of animals and play important roles in germline development, fertility, and the inheritance of genetic and epigenetic information (1,2). These structures are enriched in RNA-binding proteins, RNA helicases, Argonaute proteins, and diverse regulatory RNAs (1–3). Due to distinct morphology, subcellular localization, and historical terminology, germ granules have acquired different names across organisms, including P granules in Caenorhabditis elegans, nuage and polar granules in Drosophila, the intermitochondrial cement (IMC) and chromatoid bodies in mammalian germ cells, and Balbiani bodies in oocytes, illustrating the diversity of condensates associated with RNA regulation and small-RNA pathways (2–6). Although these structures are often discussed collectively as germ granules, their molecular composition and functional relationships are not necessarily equivalent. Understanding both their shared components and specialized molecular features is therefore essential for defining the organization and evolution of germ granules.

Recent advances in high-resolution microscopy have revealed that germ granules are not necessarily homogeneous structures. Rather, individual granules can contain spatially distinct molecular sub-compartments, exhibit core-shell organization, or associate with neighboring condensates through dynamic interfaces (7,8). These compartments exhibit distinct protein compositions and assembly requirements, while frequently occupying overlapping or adjacent cytoplasmic regions. In early embryos, for example, P granules exhibit spatially organized components with distinct distributions within the granule, including core- and shell-associated proteins, such as PGL-1 and MEG-3, respectively (9). Such observations indicate that even structures traditionally classified as a single type of granule can contain multiple molecular environments with potentially different biochemical properties.

In C. elegans, germ granules have emerged as a particularly well-characterized example of this organizational complexity (8). At least eight molecularly distinct compartments have been described, including P granule, Z, Mutator, SIMR, D, P body, E granules, and nuclear pores (10). The functional specialization of these compartments is particularly evident in C. elegans, where distinct germ-granule components participate in different aspects of small-RNA-mediated gene regulation. For example, P granules are associated with RNA surveillance and germline transcript regulation, whereas Z granules and Mutator foci are linked to small-RNA inheritance and secondary small-RNA amplification, respectively (11–13). Other compartments, including SIMR and E granules, are associated with specialized steps in small-RNA biogenesis and regulation (11,14). The enrichment of pathway-specific factors within individual compartments suggests that spatial organization contributes to the coordination of distinct RNA regulatory processes. Importantly, these compartments are not necessarily independent entities. They can interact physically and functionally, potentially allowing RNA and protein components to move between neighboring condensates or coordinate sequential biochemical reactions. For example, CGH-1, the C. elegans homolog of the P-body-associated RNA helicase DDX6, interact with Z granule and regulates the organization of P- and Z-granule-associated structures, illustrating how factors associated with one type of RNP condensate can contribute to the organization and functional interactions of neighboring compartments (15). Thus, identifying proteins enriched in particular compartments, as well as those shared among multiple compartments, can provide important insights into the molecular mechanisms underlying granule assembly, organization, and function.

Despite these advances, the molecular composition of many germ granules remains incompletely characterized. Historically, proteins exhibiting perinuclear localization in germ cells were frequently described as P-granule components, whereas more recent imaging studies have revealed that some of these proteins preferentially localize to, or are shared among, distinct P-, Z-, and other germ-granule compartments (8). A recent work has use imaging approach to define the localization of ∼70 known germ granule factors and providing valuable localization information of these at specific compartments (10). Traditional approaches, including immunoprecipitation followed by mass spectrometry (IP-MS), have identified proteins associated with established germ-granule assembly factors and molecular markers. More recently, proximity-labeling approaches, such as TurboID, have enabled the systematic identification of proteins residing near compartment-specific baits in living cells (16–18). In parallel, biochemical purification of specialized germline condensates, including mammalian chromatoid bodies and zebrafish Balbiani bodies, has provided additional information about their protein composition (19,20). Together, these approaches have generated an expanding collection of proteomic datasets from different organisms, developmental stages, and germ-granule compartments (Supplementary Table S1). However, these datasets are generally distributed across individual publications and supplementary tables, and many identified proteins have not been discussed or further characterized in the original studies. Consequently, potentially informative components remain difficult to discover, and comparisons across experiments, compartments, and organisms are challenging. The increasing availability of mass spectrometry-based datasets creates an opportunity to move beyond individual protein lists and perform integrative analyses of germ-granule composition. For example, comparing quantitative enrichment measurements across independent experiments can help identify proteins that are preferentially enriched in particular compartments, whereas examining the recurrence of proteins across independent datasets can provide evidence for reproducible association with a given granule. Similarly, identifying proteins shared between compartments or frequently recovered with different assembly factors may reveal molecular interfaces and potential functional connections between distinct germ granule compartments.

Although several databases, including PhaSepDB, DrLLPS, or PhaSePro have been developed to catalog biomolecular condensates and their associated proteins (21–23). However, our assessment of existing resources indicates that germ granules and their specialized sub-compartments remain poorly annotated and outdated, where none of the database describe distinct sub-compartments of germ granules. Furthermore, there is currently no dedicated resource that systematically integrates germ-granule proteomic datasets, preserves the experimental context of protein identification, and facilitates comparisons across compartments and organisms. Together, these limitation highlights the need for a dedicated germ granule database that incorporates updated sub-compartment localization information while retaining the original experimental annotations reported in individual studies.

To address these needs, we developed the Germ Granule Atlas, an interactive database that integrates published proteomic datasets of germ-granule-associated proteins from multiple model organisms (Figure 1). The database organizes protein identifications according to the associated organism, germ-granule compartment, experimental approach, and molecular bait used for purification or proximity labeling. Experimentally validated imaging data provide an important reference for interpreting the localization of established markers and assembly factors (10). Proteins identified through IP-MS or proximity-labeling experiments are annotated as candidate compartment-associated factors based on their experimental bait and the corresponding localization evidence. Where available, proteins identified through direct purification of defined granules, such as chromatoid bodies and Balbiani bodies, are associated with the corresponding structures. Importantly, the database retains the original experimental information and distinguishes direct localization evidence from biochemical association and proximity-based evidence.

**Figure 1:**
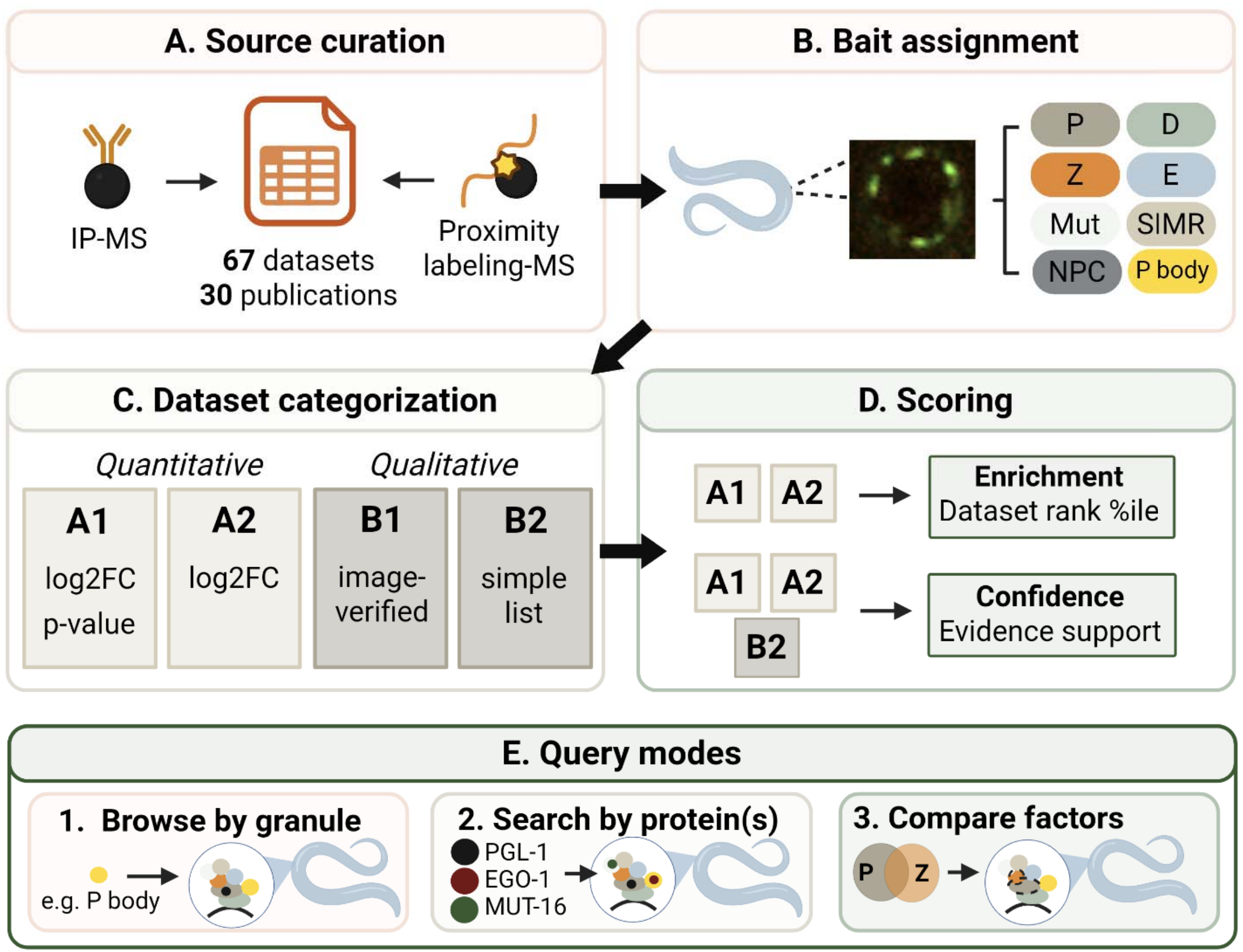
Overview of GermGranule Atlas workflow in *C. elegans*, scoring and query modes. The same strategy underlies the Atlas modules for *Danio rerio, Drosophila melanogaster, Mus musculus,* and *Xenopus laevis.* **(A)** Source curation. Published immunoprecipitation-mass spectrometry (IP-MS) and proximity labeling-MS datasets were compiled, yielding 67 datasets from 30 publications. **(B)** Bait assignment. Each dataset was assigned to a germ granule compartment (P, D, Z, E, Mutator [Mut], SIMR, nuclear pore complex [NPC], or P body) based on the image-validated localization of its bait protein, as shown by a representative germ granule image. **(C)** Dataset categorization. Datasets are classified as quantitative (A1: log2 fold change with p-value; A2: log2 fold change without p-value) or qualitative (B1: imaging-verified evidence; B2: simple list of positive hits). **(D)** Scoring. The Enrichment Score is calculated from quantitative datasets (A1 and A2) as the dataset rank percentile of each protein, while the Confidence Score integrates independent evidence groups to reflect cumulative evidence support. **(E)** Query modes. (1) Browse by a granule compartment of interest (e.g. P body), (2) search by a protein or a list of proteins, and (3) compare shared or unique factors among multiple compartments.

The Germ Granule Atlas provide search mode to examine the localization of protein of interests across various compartments. The browse mode allow user to identify factors enriched at given compartment that are shown with the ranking of enrichment or confidence score. The comparison mode provides user friendly tools to explore shared and compartment-specific components. As an example of its utility, our analysis identified the stress granule-associated protein TIAR-1 as a candidate component associated with C. elegans P- and/or Z-granule compartments, a prediction supported by independent imaging analyses (24). Together, the Germ Granule Atlas provides an integrated and evidence-aware resource for exploring germ-granule composition, identifying candidate components and molecular relationships, and generating hypotheses about the organization, function, and evolution of germline RNP condensates.

## Results

To properly assign updated localization information, we assigned published IP-MS and proximity-labeling datasets to specific germ-granule sub-compartments based on the verified imaging localization of their respective bait proteins (Figure 1A). Only datasets with bait proteins whose localization has been validated were included (Figure 1B). This strategy provides a consistent basis for integrating proteomic datasets generated using different experimental approaches. We then integrated the resulting datasets to calculate two complementary scores for each protein: an enrichment score and a localization confidence score (Figure 1C-D, see Methods for details).

In general, the enrichment score evaluates the relative enrichment of a protein within a given compartment based on quantitative measurements across proteomic experiments; Proteins are ranked according to their relative enrichment within each experiment, and these rankings are subsequently integrated across datasets to facilitate comparisons while minimizing the influence of differences in experimental platforms and measurement scales. In contrast, the localization confidence score evaluates the consistency of evidence supporting a protein’s association with a particular compartment. This score incorporates the recurrence of a protein across independent datasets, as well as supporting imaging evidence and the nature of the experimental approaches. Thus, the two scores address complementary aspects of protein association: the enrichment score reflects how strongly a protein is enriched relative to other proteins, whereas the localization confidence score reflects how convincingly its association with a particular compartment is supported by multiple lines of evidence. Together, these scores provide a systematic framework for prioritizing candidate germ-granule components and evaluating the evidence supporting their compartment association.

The Germ Granule Atlas provides several querying modes that enable users to explore the protein composition and localization patterns of germ granules (Figure 1E). Users can first select their organism of interest. Because proteomic datasets and sub-compartment localization of germ granules have been most extensively characterized in *C. elegans*, we use this organism to illustrate the different functionalities of the Atlas. These examples demonstrate how users can explore compartment-associated proteins, examine supporting experimental evidence, and compare the molecular composition of distinct germ-granule sub-compartments. (Figure 1E).

1. Browse mode: The Browse mode allows users to explore the protein composition of individual germ-granule compartments by selecting a compartment from a dropdown menu. The summary above the table reports the total number of components, publications, and datasets represented for the selected compartment. The resulting table lists all proteins identified across the curated datasets for the selected compartment, providing an overview of the available evidence supporting their association. By default, proteins are ordered first by the presence of imaging evidence and then by their ranking of Enrichment Score, and then Confidence Score. Users can customize the order of sorting criteria. For each protein, the table displays its WormBase ID, the total number of supporting evidence entries, and the breakdown of evidence from AP-MS, proximity-labeling, and imaging analyses. It also reports the protein’s overall ranking, Enrichment Score, and Confidence Score. Clicking the Detail button for an individual protein provides access to the underlying evidence, including the source publications, experimental methods, bait proteins, and relevant measurements reported in the original studies, such as fold changes and P values. This allows users to examine the experimental basis for each protein’s association with a particular compartment rather than relying solely on the integrated scores. For example, selecting the Z granule shows ZNFX-1 as the top-ranked protein due to its assignment as the founder marker of Z granule. WAGO-4, PID-2, KIN-19, and DEPS-1 occupy ranks two through five of enrichment scores with high Confidence Scores, reflecting support from multiple independent proteomic datasets (Figure 2). Indeed, these factors have been reported for their Z granule localization with imaging evidence (25,26). These examples illustrate how the integrated ranking system derived from multiple proteomic works can recover established compartment components while prioritizing additional candidates supported by convergent proteomic evidence for further investigation.
2. Search mode. The Search mode allows users to query one or multiple proteins using gene names, WormBase IDs, or other supported identifiers to examine their evidence of association across different germ-granule compartments. The resulting table summarizes, for each protein, the total number of supporting datasets and the distribution of evidence across individual compartments. For each compartment, the table displays the number of datasets in which the protein was detected relative to the total number of eligible published datasets, together with its ranking of enrichment score within that compartment. This enables users to compare the consistency and relative enrichment of a protein’s association across different compartments. Clicking on a specific compartment retrieves the underlying evidence supporting the protein’s association, including the source publications, bait or target proteins, experimental methods, dataset rankings, and quantitative measurements reported in the original studies, such as log2 fold changes and or *P* values, if available. Users can also access the original source tables and download the corresponding original data files, allowing them to examine the evidence in greater detail. For example, a search for PRG-1 reveals evidence of its association with several germ-granule compartments, including P, Z, and D granules (Figure 3). Its association with Z granules is supported by 10 of 18 eligible datasets, with enrichment ranking of evidence of 15 among 1250 identified factors. Clicking of the data summary shows that PRG-1 is detected from experiments of multiple distinct bait proteins, including WAGO-4, LOTR-1, ZNFX-1, and DEPS-1. This convergence across different baits provides broad support for PRG-1 association with Z granules. In contrast, its association with D granules is supported by 3 of 5 eligible datasets, all corresponding to CSR-1 immunoprecipitation samples from two independent studies. Therefore, PRG-1’s detection in these datasets could reflect specific PRG-1 association with CSR-1 complex rather than its stable residency in D granules. Thus, Search mode enables users not only to identify the compartments associated with a protein but also to evaluate the breadth and experimental context of the supporting evidence, helping distinguish potentially robust compartment associations from those that may arise through individual molecular interactions.
3. Comparison mode. The Comparison mode allows users to compare the protein compositions of different germ-granule compartments and identify their shared and distinct components. Users can perform three types of comparisons: intersection (proteins shared among selected compartments), union (proteins detected in any of the selected compartments), and directional differences (proteins detected in one selected compartment but not the other). Intersection and union analyses can include two or more compartments, whereas directional comparisons are performed between two selected compartments. The resulting tables report the supporting evidence for each protein, including the number of supporting datasets, Enrichment Score, and Confidence Score, allowing users to evaluate the extent and strength of evidence for compartment association. Because Mutator and SIMR foci are spatially adjacent and exhibit partially overlapping localization, identifying their distinct protein profiles provides a way to distinguish their molecular compositions despite their close spatial association (27). Indeed, comparing Mutator foci and SIMR foci identifies distinct sets of compartment-specific proteins (Figure 4). Among the factors detected in Mutator foci but not SIMR foci are MUT-2, MUT-15, and RRF-1, established components of the RNAi machinery associated with Mutator foci (28). The result table shows that these proteins are detected in at least four of the six available Mutator datasets and have high Enrichment and Confidence Scores. Conversely, search for SIMR foci but not Mutator foci factors identifies HRDE-1, HRDE-2, and NRDE-3, proteins known to localize to SIMR foci and function associated with small-RNA-mediated silencing and inheritance (14,29). These factors are detected in at least two independent datasets and also exhibit high Enrichment and Confidence Scores. Together, this comparison illustrates how the database can identify compartment-specific or shared candidate factors, generate hypotheses about the mechanisms underlying the organization and functional of distinct germ-granule compartments.

**Figure 2:**
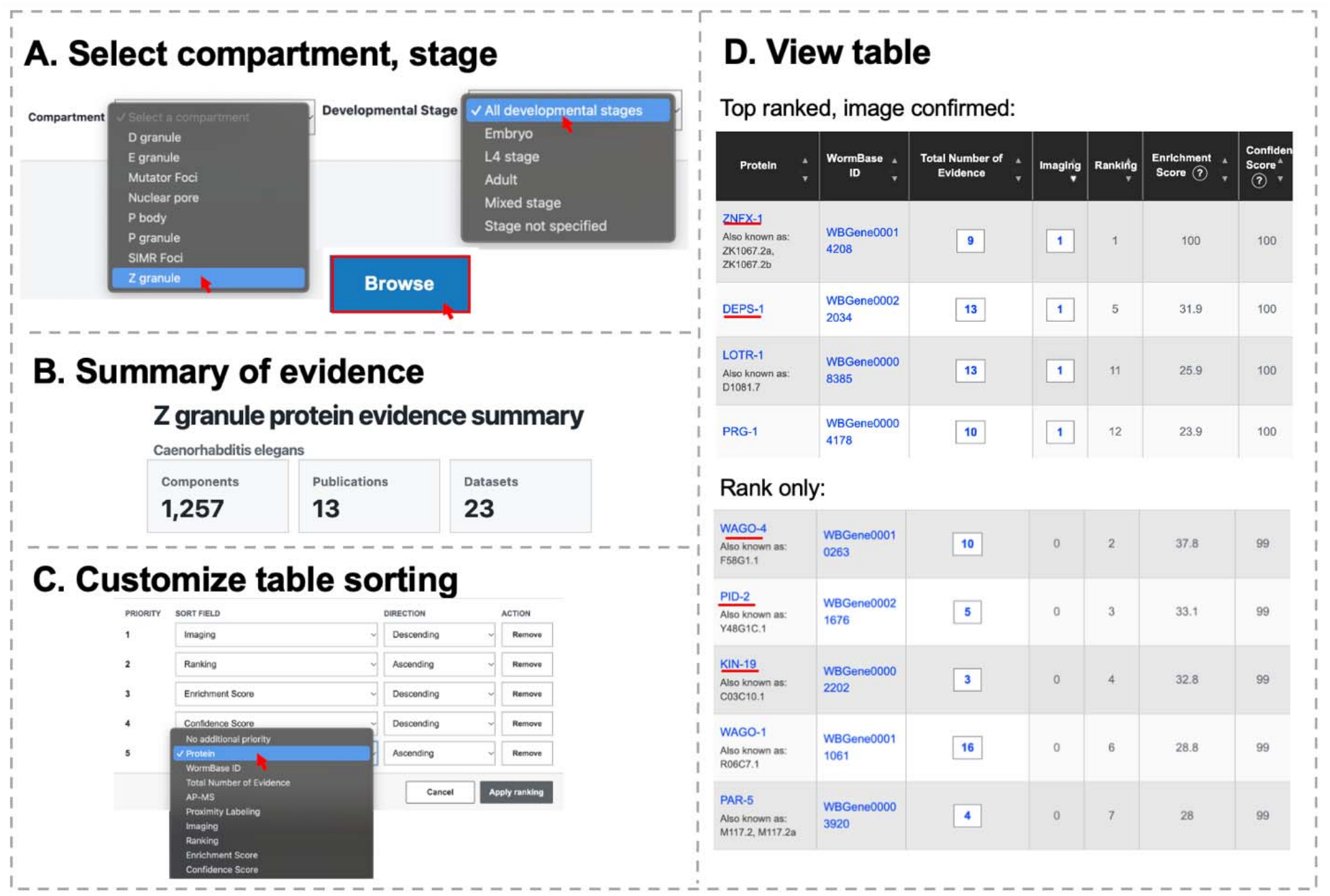
Walkthrough of GermGranule Atlas Browse mode to survey factors associated with the Z granule. **(A)** Selecting a compartment (here, Z granule) and a developmental stage (here, all developmental stages) from the drop-down menus, then clicking Browse to submit query. **(B)** Summary of the evidence for the selected compartment, showing total number of components (1,257), publications (13), and datasets (23) represented. **(C)** Customizing the table sorting. Users can arrange sort fields in ascending or descending order and apply the new fields to the table. **(D)** The results table lists each protein with the user-selected fields. By default, proteins with imaging evidence are listed first (“Top ranked, image-confirmed”), including ZNFX-1 (rank 1), DEPS-1 (rank 5), LOTR-1 (rank 11), and PRG-1 (rank 12). These are followed by proteins ranked by the remaining criteria (“Rank only”), including WAGO-4, PID-2, KIN-19, WAGO-1, and PAR-5. ZNFX-1, a curated Z granule marker, is assigned a score of 100 for both enrichment and confidence. Proteins without imaging support have their Confidence Scores multiplied by 0.99 such that their maximum possible score is 99.

**Figure 3:**
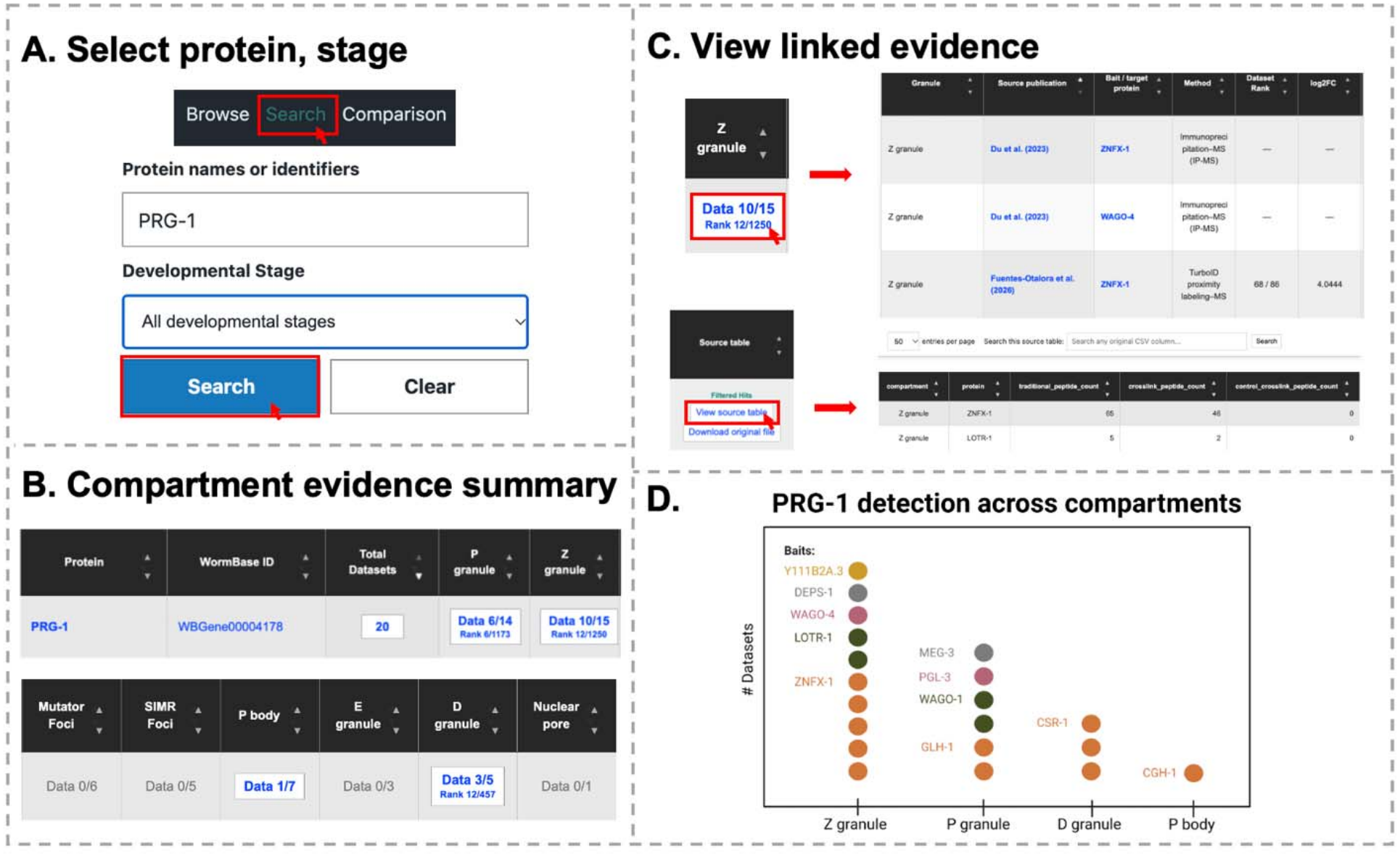
Walkthrough of GermGranule Atlas Search mode to assess PRG-1 compartment association. **(A)** Selecting a protein and developmental stage. Users choose the Search tab, enter one or more protein names/identifiers (here, PRG-1), and click Search. **(B)** Compartment evidence summary. The results table lists the protein’s WormBase ID, its total number of supporting datasets (20), and for each compartment, the number of datasets in which the protein was detected out of all eligible datasets, together with its Enrichment Score rank, if available, within that compartment. PRG-1 was detected in the Z granule (10 of 15 datasets; rank 12 of 1,250), P granule (6 of 14 datasets; rank 6 of 1,173), D granule (3 of 5 datasets; rank 12 of 457) and P body (1 of 7), and in none of the datasets for Mutator Foci, SIMR Foci, E granule, or nuclear pore. **(C)** Viewing linked evidence. Clicking a compartment entry (here, Z granule, 10 of 15 datasets) opens a table of the underlying evidence, including the source publication, bait or target protein, experimental method (for example, IP-MS or TurboID proximity labeling-MS), dataset rank and log2 fold change. The original source table can be viewed in the browser (showing the columns reported in the original study) or downloaded as the original data file. (**D**) PRG-1 detection across compartments. Each dot represents one dataset in which PRG-1 was detected, grouped by compartment and labeled by bait. Colors distinguish baits within each compartment. PRG-1 detection in Z granule is supported by datasets using several different baits (including Y111B2A.3, DEPS-1, WAGO-4, LOTR-1 and ZNFX-1), whereas its detection in D granule comes only from CSR-1 datasets.

**Figure 4:**
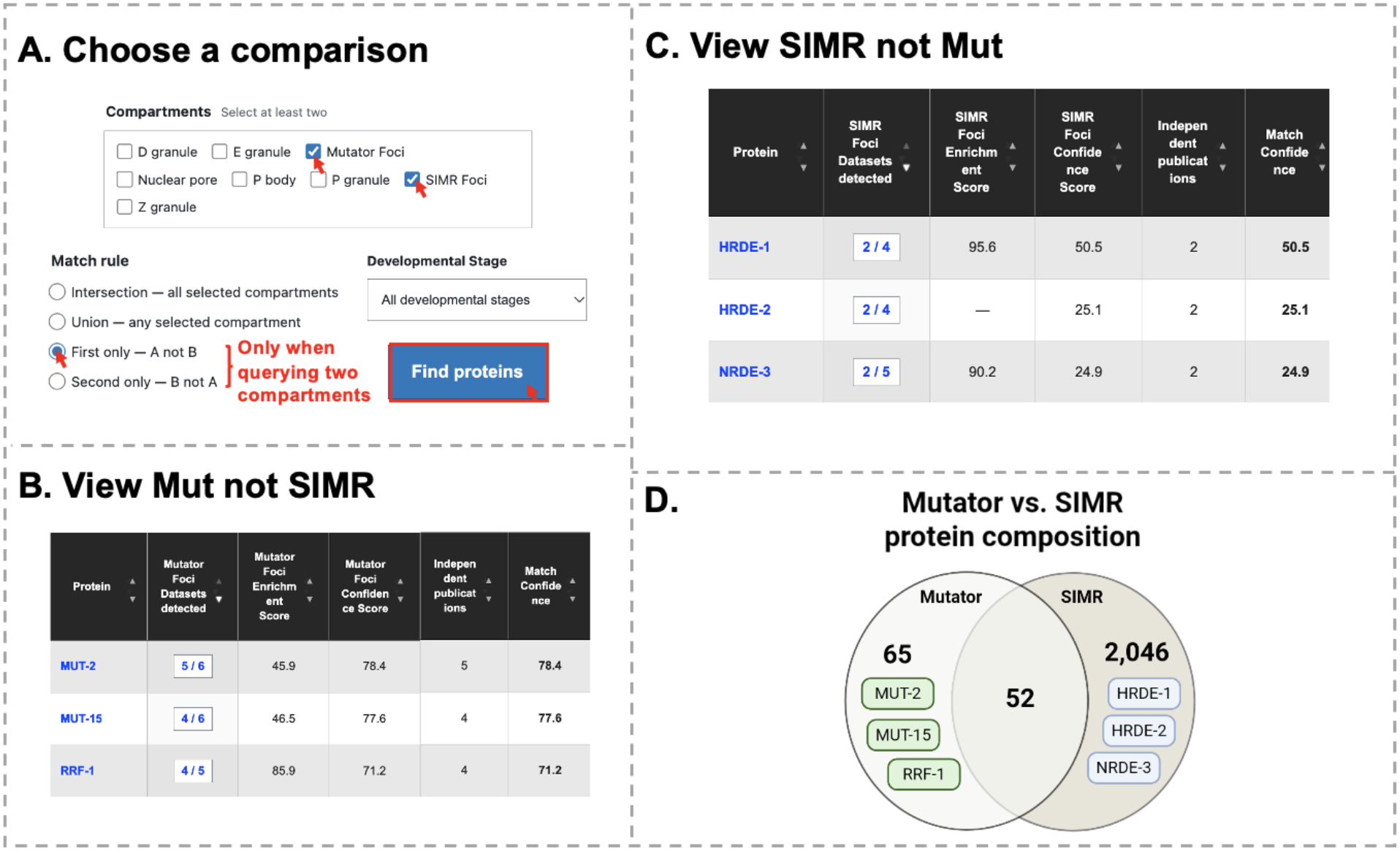
Walkthrough of GermGranule Atlas Comparison mode to compare proteins associated Mutator foci vs SIMR foci. (**A**) Choosing a comparison. Users select at least two compartments (here, Mutator foci and SIMR foci), a match rule (intersection, union, first only [A not B], or second only [B not A]; the directional rules apply only when two compartments are queried) and a developmental stage, then click Find proteins. (**B**) Proteins detected in Mutator foci but not SIMR foci. The table reports, for each protein, the number of Mutator foci datasets in which it was detected, its Mutator foci Enrichment Score and Confidence Score, the number of independent publications, and a match confidence value. MUT-2, MUT-15 and RRF-1 are shown. (**C**) Proteins detected in SIMR foci but not Mutator foci, shown with the same columns for SIMR foci. HRDE-1, HRDE-2 and NRDE-3 are shown. (**D**) Mutator versus SIMR protein composition. The Venn diagram shows the number of proteins detected only in Mutator foci (65), only in SIMR foci (2,046), and in both (52). Representative proteins from the tables in (B) and (C) are labeled in the corresponding regions. The diagram is schematic, and region sizes are not proportional to protein counts.

## Discussion

The increasing availability of mass spectrometry-based approaches has provided new opportunities to characterize the molecular composition of germ granules and other germ cell condensates. However, the resulting datasets are distributed across individual publications and supplementary materials, making it difficult to systematically compare protein composition across compartments, experimental approaches, and organisms. The Germ Granule Atlas addresses this gap by integrating published proteomic datasets into an accessible, compartment-oriented resource. By organizing protein identifications according to their associated germ-granule compartments and preserving the experimental data in which they were obtained, the atlas enables users to explore both established components and previously uncharacterized candidate factors.

The identification of TIAR-1 as a candidate component associated with *C. elegans* germ-granule compartments illustrates the utility of this integrated approach (Figure 5). Although TIAR-1 is widely recognized as stress granule factors, its identification through the atlas highlights the possibility that TIAR-1 may also participate in the organization or function of germ granules. Indeed, our recent research suggest that TIAR-1 is critical for heat-induced assembly of P body and stress granule surrounding germ granule (24).

**Figure 5:**
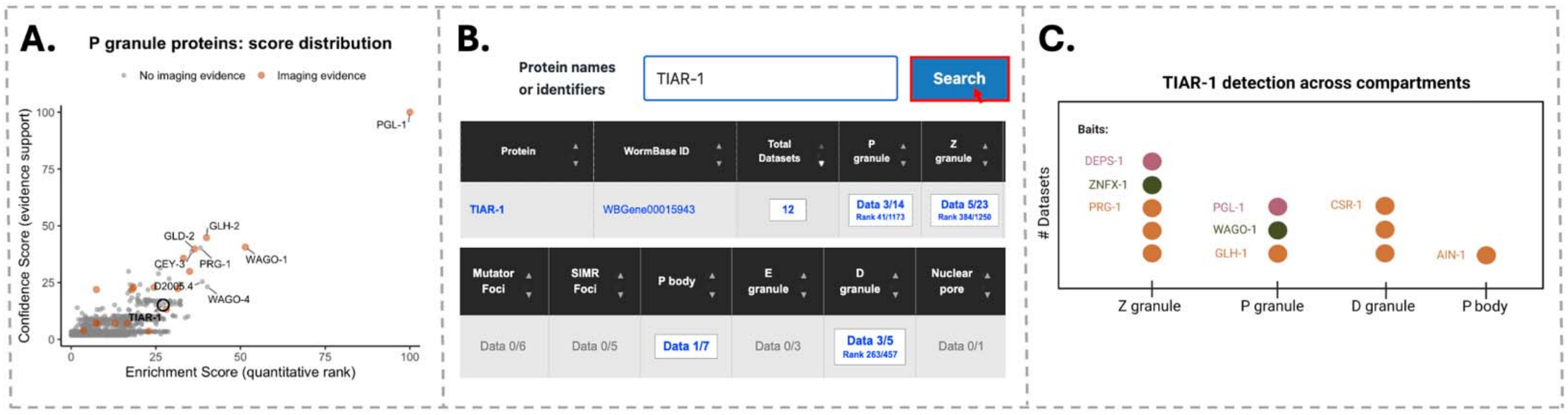
Using the GermGranule Atlas to evaluate TIAR-1 as a candidate germ granule component. **(A**) Distribution of Enrichment Score (quantitative rank) and Confidence Score (evidence support) for all proteins in the P granule dataset. Proteins with imaging evidence in the atlas are shown in orange, and all others in grey. Selected proteins are labeled, and TIAR-1 is circled. (**B**) Search mode result for TIAR-1 (WBGene00015943), showing 12 supporting datasets in total. TIAR-1 was detected in P granule (3 of 14 datasets; rank 41 of 1,173), Z granule (5 of 23; rank 384 of 1,256), P body (1 of 7) and D granule (3 of 5; rank 263 of 457), and in none of the datasets for Mutator foci, SIMR foci, E granule or nuclear pore. Our recent work reports image-confirmation of TIAR-1 localization to the P granule (24). (**C**) TIAR-1 detection across compartments. Each dot represents one dataset in which TIAR-1 was detected, grouped by compartment and labeled by bait. Colors distinguish baits within each compartment.

This example illustrates how integrating proteomic evidence with existing localization information can generate hypotheses about previously unrecognized relationships between RNA-regulatory pathways and germ-granule organization. The atlas may therefore be particularly useful for identifying candidate components that have not received extensive attention in individual proteomic studies but emerge as interesting candidates when datasets are considered collectively.

An important feature of the Germ Granule Atlas is the integration of quantitative enrichment measurements with independent evidence supporting protein association with specific compartments. Because published proteomic studies differ in experimental design and data reporting, not all datasets provide quantitative measurements such as fold changes. The enrichment score evaluates the relative enrichment of a protein within a compartment based on quantitative measurements from experiments, facilitating comparisons across datasets generated using different experimental platforms. In contrast, the localization confidence score evaluates the consistency of evidence supporting a protein’s association with a particular compartment, incorporating its recurrence across independent datasets and supporting imaging evidence. These scores address distinct aspects of protein association: a high enrichment score identifies proteins that are strongly enriched relative to other proteins in quantitative experiments, whereas a high localization confidence score highlights proteins whose compartment association is supported by multiple lines of evidence. These two scores offer distinct value because strong enrichment in experiments does not necessarily establish stable localization, while repeated identification across independent experiments can provide additional support for compartment association. Together, these scoring systems provide user distinct perspective for prioritizing candidate components while retaining the distinctions among different types of experimental evidence.

The integrated datasets also provide opportunities to investigate the molecular organization and functional specialization of germ-granule compartments. The ability to compare their proteomic compositions may help distinguish compartment-specific factors from proteins shared among neighboring condensates. Such shared components are of particular interest because they may contribute to the assembly, organization, or functional coordination of distinct compartments. For example, the CGH-1/DDX-6, a P body factors, can be found as a candidate of P granule and Z granule compartments. Our previous research has shown that CGH-1 is required for proper demixing of P granule to Z granule, supporting that CGH-1 may act at the interfaces of P body, P granule, and Z granule to regulate neighboring condensates (15). Conversely, proteins preferentially enriched in individual compartments may contribute to their specialized biochemical activities, including small-RNA production, RNA surveillance, and transgenerational inheritance. By enabling systematic comparisons of shared and compartment-specific components, the Germ Granule Atlas provides a resource for identifying candidate factors involved in these processes and generating hypotheses about how germ-granule architecture contributes to RNA regulation.

The comparative collection of datasets from different organisms further provides an opportunity to explore the conservation and diversification of germline RNP condensates. Despite substantial differences in their morphology, developmental context, and nomenclature, germ granules across organisms frequently contain proteins associated with RNA regulation, including PIWI-pathway components, VASA/DDX4, and P-body-associated factors (3). The recurrence of these protein families across different germline condensates suggests that certain molecular modules may be broadly reused in organizing germline RNA metabolism. At the same time, differences in their composition and relative abundance may reflect organism-specific adaptations and the specialized regulatory functions.

Several limitations should be considered when interpreting the data in the Germ Granule Atlas. First, the representation of individual organisms and germ-granule compartments remains uneven, reflecting differences in the availability of published proteomic datasets and the extent to which particular condensates have been investigated. Second, the experimental approaches represented in the database measure different types of molecular association. IP-MS identifies proteins recovered in association with a bait-containing complex, whereas proximity labeling captures proteins within the molecular neighborhood of a bait. Similarly, proteins identified through biochemical purification may include both resident components and proteins associated with the isolated structure. Therefore, identification in a proteomic dataset alone does not establish direct interaction or definitive localization within a particular compartment. Third, differences in experimental design, control selection, mass spectrometry platforms, and data-reporting practices can affect the quantitative and qualitative evidence available for individual proteins. Although within-experiment ranking and integration across independent datasets help facilitate comparisons, the enrichment and localization confidence scores should be interpreted as complementary indicators rather than definitive measures of protein residency.

Future expansion of the Germ Granule Atlas will provide opportunities to address these limitations and further broaden its utility. Additional proteomic and proximity-labeling datasets from underrepresented organisms and developmental stages will improve the coverage of germline condensates and facilitate more comprehensive comparative analyses. Moreover, systematic and unbiased characterization of both protein and RNA components will be particularly valuable for identifying molecular pathways that have not been extensively examined using traditional marker-based approaches. Integration of RNA-sequencing, RNA-binding protein interaction, and RNA localization datasets could further reveal how RNA composition contributes to the organization and functional specialization of individual compartments. Combining these molecular datasets with high-resolution imaging and functional genetic analyses will also be important for distinguishing stable compartment residents from transiently associated or neighboring factors. Ultimately, such integrated analyses may help move the field beyond cataloging individual germ-granule components toward understanding how their molecular composition, spatial organization, and developmental remodeling collectively determine germline function.

## Method

### Categories of datasets

The datasets are separated into two main categories based on the types of information provided. Category A, which provide quantitative enrichment information, such as protein A is enriched for specific fold over control, and category B, which only provide qualitative data, such as list of proteins enriched. Each category is further divided into four classes: A1: Datasets with both log2 fold change and a p-value. A2: Datasets without a p-value but with log2 fold change that can be used for ranking. B1: Imaging evidence. B2: Qualitative positive-hit evidence (Figure 1C).

### Calculation of enrichment scores

The Enrichment Score uses A1 and A2 quantitative datasets since these datasets provide an enrichment magnitude that can be used to rank proteins within the datasets.

Enrichment Score = 0.99 x mean of the dataset percentile of datasets from distinct baits

Within each dataset, proteins are ranked by log2 fold change to calculate the dataset percentile as: 100 x (N - descending mid-rank) / (N - 1)

N is the number of quantitative rows in the dataset. Tied proteins receive the same average rank. The highest-ranked protein receives or approaches 100, while the lowest-ranked protein receives 0. If a protein appears in at least one A1 or A2 dataset for a specific compartment but is absent from another applicable dataset for the same granule, it receives a last-place score of 0 in the latter dataset. A dataset is excluded when the protein itself is the bait. For calculate dataset percentile, dataset scores generated using the same bait are averaged first. The resulting bait-level scores are then averaged:

This bait-balanced model prevents a frequently studied bait from dominating the result simply because it has more datasets. It therefore gives more emphasis to proteins supported across different baits.

### Calculation of confidence score

The Confidence Score is a 0–100 index of evidence for protein association with a compartment. We use eligible positive rows from published, curator-verified A1 and B2 datasets and exclude self-bait rows. For an A1 enrichment hit, we use the adjusted p-value or q-value when available and otherwise use the raw p-value. The Atlas generally requires p/q < 0.05. For Fuentes-Otalora et al. (Atlas publication 38), the reported BFDR threshold is inclusive (BFDR ≤ 0.05). A1 row support is S(p) = min(1, −log10(p) / 3).

Reported values of zero are bounded at 10⁻³□□ before this conversion. For a B2 author-supported hit, we apply the same conversion to the documented significance cutoff and cap row support at 0.5. When no cutoff is documented, we use 0.05 as a class-level scoring parameter. B2 cutoff values are assigned at the dataset level. A2 data contribute to the Enrichment Score.

For each protein–compartment pair, we take the median of eligible row supports within each dataset and then the median of dataset supports within each publication–bait group. For each publication j, we sum its bait-group supports and cap the sum at 1. Let T be the sum of the capped contributions across publications.

Base score = 100 × [1 − exp (−T / 1.5)].

We then adjust this base score using the observed A1 hit rate. For a given protein and compartment, we compare A1 records that share an assay method and developmental-stage group with an eligible A1 hit. The eligible stage groups are embryo, L4 and adult. Comparable records must report a measured quantitative effect and a p/q-value, or explicitly record non-detection. Self-bait rows, censored or imputed observations, and missing source-table entries are excluded. We count distinct publication–bait groups across comparable conditions. A group counts as a hit if it contains any eligible A1 hit. Let R be the number of hit groups divided by the number of comparable groups. When there is no comparable A1 group, the hit-rate multiplier is 1. This calculation uses the recorded A1 observations for the protein. The public Data x/y display counts datasets in the selected compartment.

Confidence Score = Base score × sqrt (0.5 + 0.5 × R) × I.

The imaging multiplier I is 1 when the protein–compartment pair has published, verified B1 localization evidence and 0.99 otherwise. The seven curator-designated marker pairs are assigned a final Confidence Score of 100. The published granule-level scores aggregate evidence across developmental stages. These scores are evidence indices for prioritizing candidates.

## Acknowledgements

This work is supported in part by the National Science and Technology Council of Taiwan (NSTC 113-2221-E-006-135-MY3 and NSTC 114-2221-E-006-151-MY3) grants to W.-S.W., and the NIH grants T32GM144292R35 to M. B. and R35GM164060 to H.-C.L.

